# Associations Between Genomic DNA dynamics and Chromatin Density Features in Living Cells

**DOI:** 10.64898/2026.11.30.770378

**Authors:** Xinyi Chen, Yanyu Zhu, Kenaj Washington, Tse-Kai Chan, Nikhiya Shamsher, Zhehao Zhang, Lei S. Qi

## Abstract

The dynamics of 3-dimensional (3D) genomic DNA in living cells encodes rich information about the organization of chromatin and the cellular state. At the molecular level, the motion of individual chromatin loci is shaped by both the biophysical properties of chromatin and the organization of the surrounding nuclear environment. Recent advances in live-cell imaging technologies, including Oligo-LiveFISH, now enable high-resolution tracking of both repetitive and non-repetitive genomic loci across diverse cell types and cellular contexts. However, current image analysis pipelines remain low-throughput and require substantial manual effort, limiting large-scale computational analyses of chromatin dynamics.

Here, we developed an automated image analysis pipeline, CrisprTrack (CRISPR-mediated Chromatin Dynamics Tracking), for extracting chromatin trajectories from live-cell microscopy datasets and uncovering novel biological information encoded in genomic DNA motion. Using engineered trajectory features together with Random Forest and deep learning models, we found that genomic DNA movement measured in 2-dimension (2D) predicts global and local Hoechst intensity more reliably than the spatial position of the locus within its nucleus when training and test data came from different nuclei. This pattern was also supported by repeated train–test splits, although prediction of absolute Hoechst intensity was less reliable across experimental batches.

Together, our work establishes a scalable automated framework for quantitative analysis of chromatin dynamics and demonstrates that live-cell DNA trajectories may encode biologically meaningful information about chromatin organization, providing a foundation for future machine learning and representation learning approaches for 3D chromatin dynamics.

## 1 Background

Genomic DNA dynamics are critical for cellular functions in health and disease. The movement of chromatin DNA loci in living cells encodes rich information about chromatin architecture, transcriptional regulation, local environment and interacting factors, and the overall cellular state (e.g., cell cycle) (Figure 1a) [1]. Oligo-LiveFISH is a novel imaging-based technology that can track diverse genomic loci at high spatial and temporal resolution in a broad range of cell types in both 2D and 3D, including primary cells (Figure 1b) [3]. Combined with super-localization microscopy, the imaging datasets create new opportunities for computational modeling of chromatin dynamics (Figure 1c).

**Figure 1:**
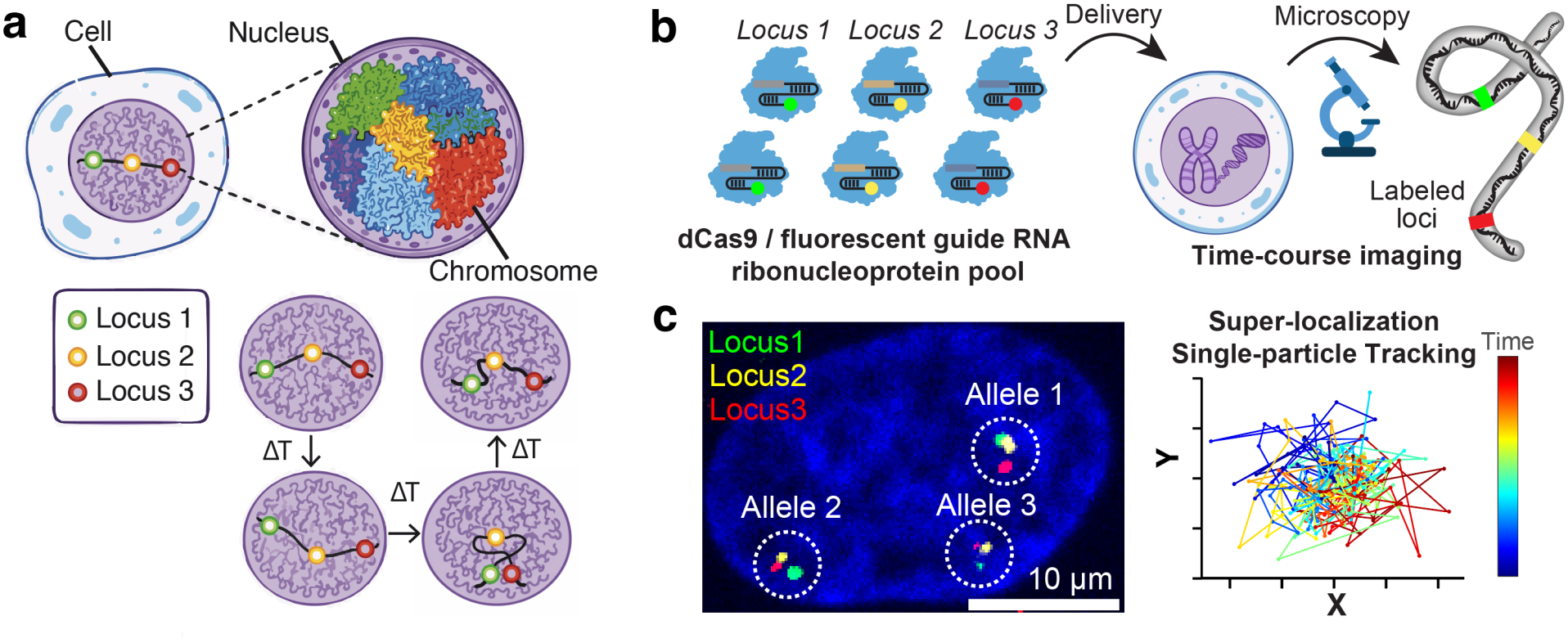
a, The 3-dimensional (3D) chromatin DNA dynamics is an important aspect of chromatin organization. Adapted from ref [2]. b, Chromatin DNA loci dynamics can be tracked with CRISPR-based imaging techniques, including Oligo-LiveFISH, where dCas9 and fluorescently-labeled guide RNA can be introduced into cells to label genomic loci of interest. c, Trajectories of DNA loci can be analyzed from time-course imaging data through super-localization microscopy and single-particle tracking. Adapted from ref [3].

Despite these advances, current chromatin dynamic trajectory extraction pipelines remain low-throughput and difficult to scale, limiting efforts to apply machine learning approaches to chromatin motion datasets. To address this limitation, we developed an automated image analysis pipeline for large-scale extraction of 2D genomic DNA trajectories. Specifically, we investigated whether chromatin loci movement could predict nuclear properties such as local chromatin density and locus-to-membrane distance. While our primary focus here is understanding what biological information is encoded in chromatin motion, this work establishes a foundation for future large-scale modeling and representation learning of genomic DNA dynamics.

## 2 Methods

### 2.1 Datasets

Our dataset is derived from a recent study from the Qi lab on visualizing and tracking human cell chromatin DNA dynamics using Oligo-LiveFISH [3], consisting of multi-channel time-course live-cell microscopy datasets in .nd2 format. Each field of view contains approximately 15 nuclei with 3–4 labeled genomic loci per nucleus together with Hoechst nuclear staining. Hoechst is a blue-fluorescent, DNA-binding dye used as nuclear counterstains in fluorescence microscopy.

### 2.2 DNA trajectory analysis pipeline

We developed an automated image analysis pipeline that performs nuclear segmentation, drift correction, fluorescence spot detection, single-particle tracking, and trajectory filtering. Nuclear segmentation was performed using *µ*SAM [4] followed by custom post-processing, while trajectory refinement used previously published 2D Gaussian fitting methods for subpixel localization [5, 6, 7]. For datasets containing adjacent genomic loci labeled in different fluorescence channels, trajectories were spatially matched to identify neighboring loci pairs. The pipeline parameters have been optimized iteratively so that, for each time frame, the DNA trajectory generated from the automatic pipeline deviates by less than 1 nm from the result of expert manual analysis.

The pipeline proceeds in three sequential stages. In Stage 1, a reference trajectory is extracted for each fluorescently labeled locus using a multi-pass nearest-neighbor tracking strategy. The time-averaged green channel image (representing the highest-signal reference locus) is thresholded at mean +*k×* standard deviation to identify up to five candidate loci. Each candidate is tracked frame-by-frame and validated against per-frame nuclear masks generated by Gaussian-smoothed Otsu thresholding. For adjacent loci whose detection regions overlap, candidate spots are jointly seeded across seed frames and assigned to individual loci using the Hungarian algorithm to minimize average displacement from the green reference anchor; large fluorescence blobs potentially arising from merged signals are re-examined at progressively higher detection thresholds to recover sub-components. Red and purple channel loci are tracked with a primary nearest-neighbor constraint plus a spatial proximity fallback anchored to the co-localized green locus, ensuring continuity even when frame-to-frame displacements are large. In Stage 2, MATLAB-based single-particle tracking independently processes the TIFFs from all three channels: each frame is band-pass filtered to suppress camera noise, candidate spots are auto-thresholded from the first frame, and their positions are refined to sub-pixel precision by 2D Gaussian fitting within a 9-pixel × 9-pixel region. The detected positions are then linked into trajectories, allowing for a maximum displacement of three standard deviations of expected diffusive motion (calculated from an estimated diffusion coefficient), with tolerance for blinking gaps of up to three frames and a minimum trajectory length of three frames. In Stage 3, each reference trajectory from Stage 1 is matched to its best-corresponding MATLAB trajectory from Stage 2 by greedy one-to-one assignment on minimum average Euclidean distance over shared frames, with pairs exceeding 2,000 nm average distance or fewer than 5 shared frames rejected, yielding the final subpixel-localized trajectory CSVs used for downstream analysis. (Figure 2)

**Figure 2:**
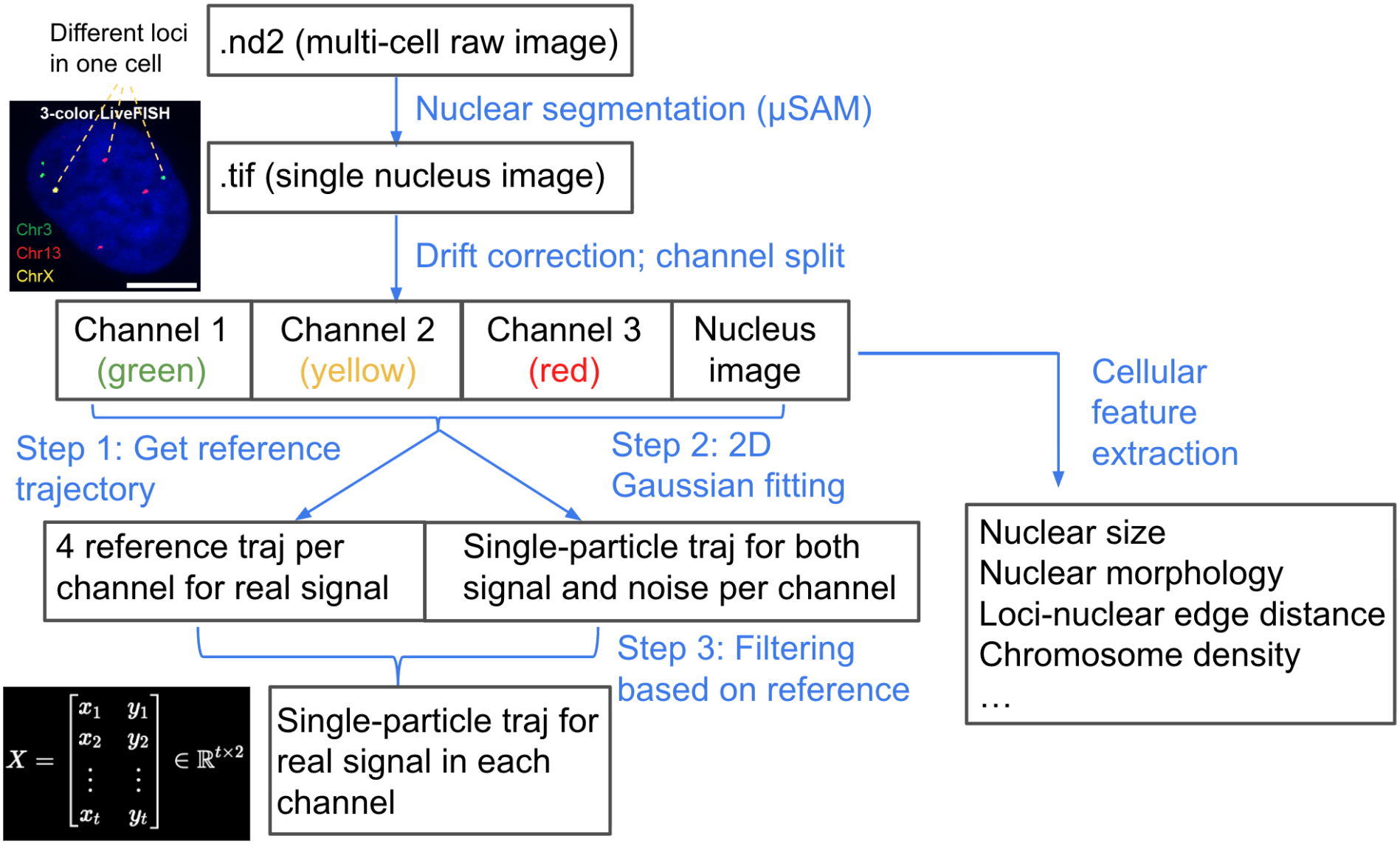
Schematic for automatic image analysis pipeline for extracting DNA trajectory data and cellular feature data from raw images.

After filtering, we obtained 1,682 high-confidence trajectories across 506 nuclei spanning all three fluorescence channels. Each trajectory is represented as a (*T ×* 2) matrix containing the (*x, y*) coordinates of a genomic locus over time, with 10–30 frames per trajectory.

### 2.3 Cellular feature extraction

For each nucleus in each time frame, we extracted morphological features from the segmentation masks: area (*µ*m^2^), perimeter, circularity (4*π ·* area/perimeter^2^), eccentricity, solidity (area to convex hull area ratio), and major/minor axis lengths. For each tracked locus, we computed spatial context features: distance to the nuclear membrane (nm), distance to the nuclear centroid (nm), normalized radial position, and local chromatin density measured as the mean Hoechst intensity in a local window around the locus normalized by the nuclear mean (Table 1). Trajectory coordinates were registered to segmentation masks to verify loci fell within nuclear boundaries (83.9% passed). For each genomic locus, 13 nucleus-level features are extracted, while 6 loci-level features are extracted, respectively. Local intensity was measured within an 11×11-pixel window using in-mask pixels; prediction targets were summarized by the median across annotated frames of each locus track.

**Table 1:** Extracted features for each nucleus and tracked locus at each time frame. Nuclear features are computed from binary segmentation masks; locus features are computed by registering trajectory coordinates to the corresponding mask.

| Feature | Definition | Biological relevance |
|---|---|---|
| *Nuclear morphology* |  |  |
| Area (µm<sup>2</sup>) | Pixel count × pixel size<sup>2</sup> | Cell cycle stage; swelling |
| Perimeter | Boundary length (nm) | Nuclear envelope integrity |
| Circularity | 4π · area/perimeter<sup>2</sup> | Shape regularity (1.0 = circle) |
| Eccentricity | Fitted-ellipse eccentricity | Elongation under mechanical stress |
| Solidity | Area / convex hull area | Boundary irregularity |
| Major axis lengths | Major axes of nucleus (nm) | Anisotropic deformation |
| Minor axis lengths | Minor axes of nucleus (nm) | Anisotropic deformation |
| Bounding box height | Height of the smallest enclosing rectangle (nm) | Anisotropic deformation |
| Bounding box width | Width of the smallest enclosing rectangle (nm) | Anisotropic deformation |
| Orientation | degree angle of the major axis of the best-fit ellipse | N/A |
| Mean nucleus intensity | Hoechst mean intensity in whole nucleus | Global chromatin compaction |
| Median nucleus intensity | Hoechst median intensity in whole nucleus | Global chromatin compaction |
| Nucleus intensity std | Standard deviation in nuclear Hoechst intensity | Chromatin compaction heterogeneity |
| *Locus spatial context* |  |  |
| Membrane dist. (nm) | Min. distance to mask boundary | Peripheral vs. interior positioning |
| Centroid dist. (nm) | Distance to nuclear centroid | Peripheral vs. interior positioning |
| Radial position | Normalized 0 (center) – 1 (edge) | Radial organization |
| Local intensity | Mean Hoechst mean in local window | Chromatin compaction state |
| Local intensity std | Standard deviation of local Hoechst intensity | Chromatin compaction state |
| Local to nucleus ratio | Hoechst mean in local window / nuclear mean | Chromatin compaction state |

### 2.4 Baseline modeling

To construct interpretable representations of chromatin dynamics, we extracted a set of 18 engineered features that summarize complementary aspects of genomic DNA motion. These features were selected based on previous work in single-particle tracking and chromatin dynamics analysis [8, 9, 10, 11] and can be broadly grouped into four categories:

The 18 implemented inputs comprise coordinate variances in *x* and *y*; mean and maximum step size, displacement variance, total path length, net displacement and straightness; mean, variance and median turning angle; turning-angle autocorrelation at lags one and two; lag-one autocorrelations of speed and displacement direction; and total power, peak frequency and spectral centroid of the step-size power spectrum. These retain the geometric, local dynamic, temporal and spectral categories of the original analysis.

Collectively, these features provide an interpretable, low-dimensional summary of chromatin trajectories and have been widely employed in single-particle tracking, polymer physics, and chromatin dynamics studies. We hypothesized that these descriptors capture biologically meaningful information regarding the local chromatin environment and cellular state.

We used 751 green-channel trajectories for sequence modeling, with training and test data separated by nucleus. Features normalized by nucleus area were excluded to prevent indirect leakage of morphological targets into the set of features. Five-fold cross-validation on the training set was used for hyperparameter selection; final model performance is reported as *R*^2^ on the held-out test set.

Elastic Net and Random Forest models [12] were used as baseline models. For Elastic Net, inputs were additionally standardized with zero mean and unit variance before fitting. Hyperparameters were selected by grouped cross-validation on the training nuclei: grid search over 20 log-spaced regularization strengths (*α ∈* [10^*−*4^, 10]) and three mixing ratios (*l*_1_-ratio *∈* {0.1, 0.5, 0.9}) for Elastic Net; randomized search over tree depth, minimum leaf size, number of estimators, and feature subsampling fraction for Random Forest. A mean-prediction baseline (DummyRegressor predicting the training-set mean) was included as a sanity-check reference; a useful model was required to exceed this baseline on the held-out test nuclei.

### 2.5 Deep learning modeling

To investigate whether chromatin dynamics alone carry predictive information not captured by hand-engineered summaries, we trained two deep learning architectures that operate directly on the raw trajectory step vectors. Prior work has shown that both 1D convolutional networks and recurrent architectures can recover diffusion properties from raw particle trajectories [13, 14, 15], motivating our choice of two model families we modeled side by side [16] (Figure 3). Each trajectory was converted into a sequence of consecutive frame-to-frame displacements (Δ*x*_*t*_, Δ*y*_*t*_) in nanometers, only retaining steps between consecutive frames (frame gap = 1) to exclude intervals affected by fluorophore blinking gaps. Sequences were zero-padded to a max length of 29 time steps with a boolean validity mask — discarding trajectories with fewer than three retained steps; retained steps could come from separate uninterrupted runs. We trained deep learning models for seven representative prediction targets due to their high biological significance.

**Figure 3:**
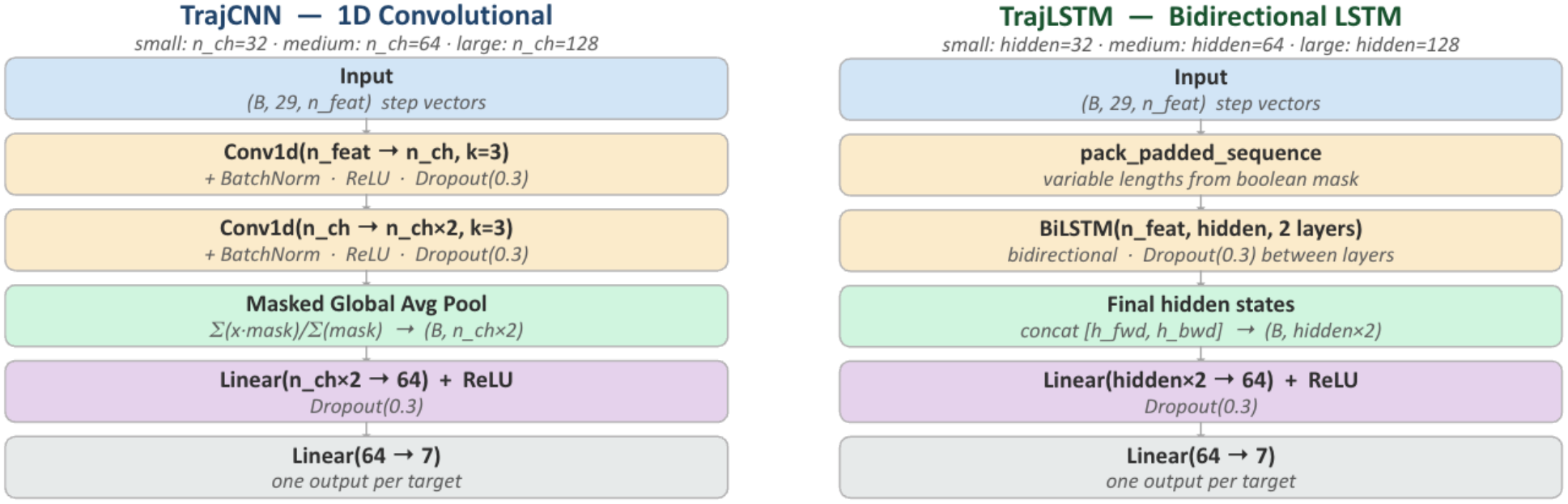
Architecture diagrams for TrajCNN (left) and TrajLSTM (right). Both predict seven representative nuclear targets jointly from padded step-vector sequences.

TrajCNN is a 1D CNN consisting of two consecutive Conv1d layers, each with kernel size 3, followed by batch normalization, ReLU activation, and dropout (rate 0.3). After these layers, masked global average pooling is applied to handle variable sequence lengths. The resulting feature vector passes through a two-layer regression head predicting all targets jointly. By design, the convolutional layers are well-suited to capture local temporal motifs within the step sequence, such as short bursts of confinement or sudden changes in direction, which are established characteristics of diffusion behavior [13].

TrajLSTM is a two-layer bidirectional LSTM that handles variable-length sequences via packed padding and compresses it to a fixed vector by concatenating the forward and backward final hidden states before finally passing them through the same regression head as the CNN. The bidirectional design was employed to capture long-range temporal dependencies across the full trajectory in both directions, following the approach of Bo et al. [14]. We performed an architecture sweep in which both deep learning model classes were evaluated at three capacity variants (small/medium/large with 32/64/128 channels or hidden units), yielding six DL variants in total.

All models were trained with masked MSE loss to handle per-sample missing targets, AdamW optimizer (learning rate = 10^*−*3^, weight decay = 10^*−*4^), cosine annealing learning rate schedule over 150 epochs, and early stopping with patience 20 on a 10% internal validation split. We evaluated three input representations: Cartesian (Δ*x*_*t*_, Δ*y*_*t*_), Polar (step size, turning angle), and Combined (all four). Data splitting used GroupShuffleSplit [17] (test_size = 0.20) by nucleus identity, with zero nucleus overlap; the seed-42 example yielded 608/143 training/test trajectories, while the three reported seeds yielded 617/134, 601/150 and 602/149. These sequence-model results are reported as mean *±* std over three independent random seeds. The 10% internal validation subset was selected at the trajectory level within the outer training set.

### 2.6 Repeated-split robustness and diffusional descriptors

As additional validation, we evaluated CNN, LSTM, an engineered-feature MLP and random forests over 20 random seeds. The outer nucleus-grouped split held out 20% of nuclei; each seed changed the held-out population and stochastic fitting. For the MLP validation, the 18 engineered inputs were median-imputed and standardized using training-set statistics. The network used hidden layers of 64 and 32 units with ReLU activations and dropout of 0.3, followed by seven regression outputs. Training used masked MSE loss, AdamW, a cosine-annealed 150-epoch schedule and early stopping with patience 20. Five-fold grouped cross-validation within the seed-0 training set selected learning rates from 10^*−*3^, 3×10^*−*4^ and 10^*−*4^, with weight decay 10^*−*4^ and 64 channels or hidden units for the sequence models. The selected learning rate was 10^*−*3^ for all three neural models in the nucleus-grouped analysis. These selected settings were then reused across the 20 evaluations, rather than reselected within every outer split. Early-stopping validation remained trajectory-level within the outer training set.

A separate baseline represented each trajectory with 15 hand-engineered diffusional descriptors and fitted a 200-tree random forest, with missing values imputed from training data. These descriptors summarized short-lag MSD, step-size distribution, displacement, path length, straightness, efficiency, radius of gyration, asymmetry and turning angles. They were computed from the reconstructed sequence of retained displacements at one-frame increments and were not interpreted as calibrated physical diffusion constants. The historical neural and engineered-feature loaders used different eligibility rules; consequently, the repeated-split summaries are not a paired comparison on identical records.

We report mean *R*^2^ and Pearson correlation across runs. The archived intervals were calculated as the mean plus or minus 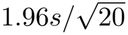, where *s* is the sample standard deviation across runs. They describe uncertainty in the run mean conditional on this dataset and protocol, rather than the range of performance expected in new experiments. Later test nuclei may have contributed to initial hyperparameter selection. These repeated-split results are sensitivity analyses conditional on this dataset and selection protocol; they do not constitute fully independent nested evaluations. A further analysis trained on either of the two historical batches and evaluated the other, using model selection within the training batch.

## 3 Results

### 3.1 Evaluations

Table 2 summarizes test *R*^2^ for Random Forest and sequence models across seven representative nuclear targets. All Best DL results reflect the architecture sweep under Cartesian input; the Combined representation was ablated separately and is not reflected here.

**Table 2:**
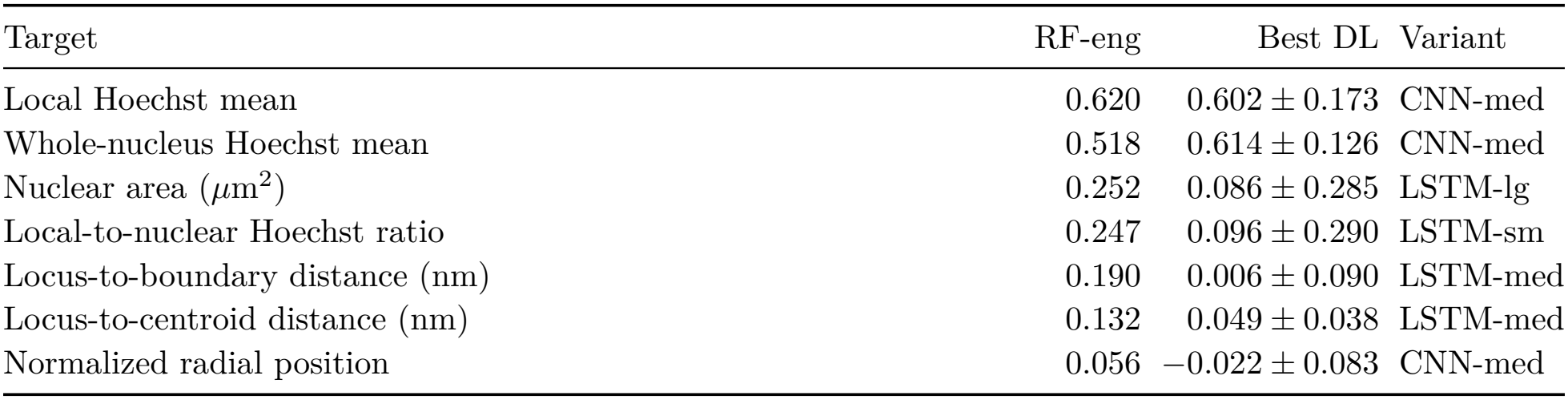
Test *R*^2^ for nuclear feature prediction from chromatin trajectories. Best DL reports mean*±* sample standard deviation across three nucleus-grouped splits of the 751-trajectory neural-loader cohort. RF-eng uses target-specific eligible records from the engineered-feature table and training-only grouped tuning. Best DL is the Cartesian-input architecture with the highest observed mean test *R*^2^ for each target.

### 3.2 Analysis

#### Trajectory dynamics predict Hoechst intensity more reliably than locus position

Hoechst intensity reflects local DNA density and thus serves as a proxy for the degree of molecular crowding experienced by a chromatin locus within its surrounding nuclear environment. Both Hoechst local mean intensity (local_intensity_mean) and Hoechst whole-nucleus mean intensity (nuc_intensity_mean) are predicted with *R*^2^ *≈*0.60 by TrajCNN-medium, consistent across three independent seeds (*±*0.13–0.17). Chromatin confinement and molecular crowding are plausible contributors to this association, but predictive performance alone does not establish a compaction mechanism or separate biological effects from acquisition effects.

Moreover, these targets are also predicted by the Random Forest model based on engineered features, with strong performance for Hoechst local mean intensity (*R*^2^ = 0.620) and moderate performance for Hoechst whole-nucleus mean intensity (*R*^2^ = 0.518). Deep learning showed no clear advantage over Random Forest. The Random Forest model offers more interpretability compared to CNN. Among all engineered features, the total path of DNA loci movement (total_path_length_nm) and Mean step size between each time frame (mean_step_size_nm) are the consistent top features contributing to the prediction of Hoechst local mean intensity and Hoechst whole-nucleus mean intensity. This suggests that DNA locus mobility is predictive of Hoechst-derived chromatin density features.

Position measures were less predictable than absolute Hoechst intensity in these evaluations. For membrane distance, centroid distance and radial position, the tuned RF gave *R*^2^ = 0.190, 0.132 and 0.056, respectively. Step vectors are relative displacements and do not directly retain absolute position, although indirect associations with position can remain. Together, these results suggest that DNA trajectory dynamics carry more predictive information about global and local Hoechst intensity than about locus position under the evaluated conditions.

#### Input representation and architecture ablations

Across three input representations evaluated on CNN-large, the combined four-feature input (Cartesian + Polar) outperforms Cartesian alone for CNN (*R*^2^ = 0.55 vs. 0.48), while rotation-invariant polar features alone perform worst (*R*^2^ = 0.35). This ordering suggests sensitivity to input representation. It does not establish a particular oscillatory or compaction mechanism; orientation-dependent acquisition and tracking effects could also contribute. For LSTM, Cartesian alone matches or exceeds Combined (0.39 vs. 0.31), consistent with the recurrent hidden state already integrating the full sequence context, such that adding redundant features increases noise at this dataset size [16]. Attempted data augmentation via time reversal and random rotation consistently hurts intensity prediction (Δ*R*^2^ = −0.18 for local_intensity_mean), with time reversal and rotation applied together, leaving their individual effects unresolved, while slightly helping geometric targets where rotational symmetry is a more appropriate prior.

### 3.3 Robustness across random splits and model representations

To assess the robustness of the Hoechst intensity-associated signal to the choice of training and test nuclei, we extended the evaluation to 20 random seeds using the protocol described in Section 2.6. Across these runs, the CNN gave mean *R*^2^ = 0.379 for local Hoechst intensity and 0.396 for whole-nucleus intensity, with approximate run-mean intervals of 0.253–0.505 and 0.290–0.502, respectively. Mean Pearson correlations were 0.671 and 0.675. The mean *R*^2^ values were lower than those from the three-seed evaluation in Table 2, but the additional runs retained predictive information about both intensity targets.

After training-set imputation and standardization, the engineered-feature MLP achieved mean *R*^2^ = 0.238 and 0.260 for local and nuclear intensity. These results provide additional validation that the engineered trajectory features contain intensity-associated information. The diffusional-descriptor forest gave 0.399 and 0.435, and the engineered-feature forest gave 0.409 and 0.426 (Table 3). Both intensity targets were more predictable than the positional targets in these summaries. These observations favor an intensity-versus-position distinction and do not establish a general neural-network advantage. Supplementary Tables S1 and S2 report all seven targets.

**Table 3:**
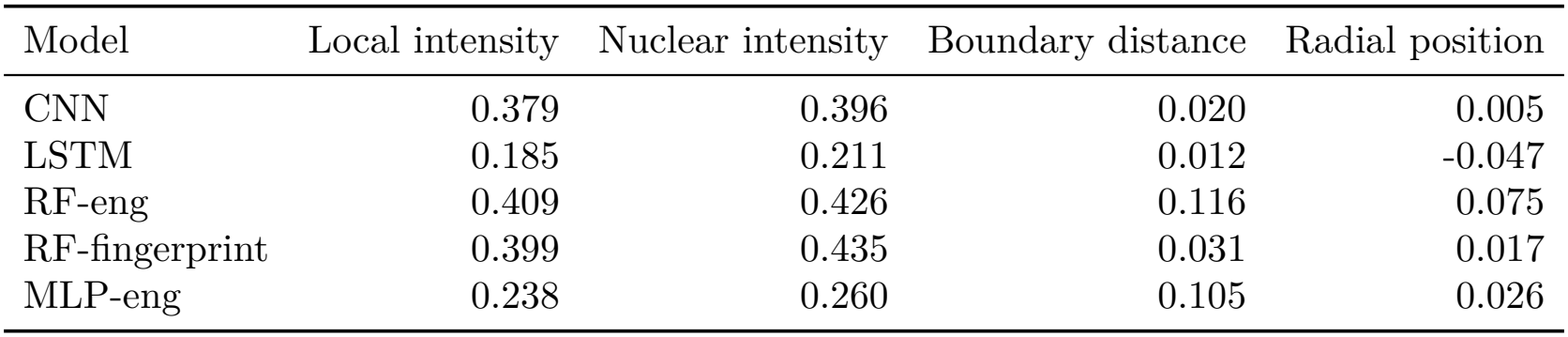
Additional nucleus-grouped robustness analysis. Mean *R*^2^ across 20 runs. RF-eng and MLP-eng use the 18 engineered inputs; RF-fingerprint uses 15 diffusional descriptors. Loader eligibility can differ across representations, so these are descriptive summaries rather than paired model tests.

To test whether predictions generalized to a separately acquired imaging batch, we trained the CNN, LSTM, engineered-feature MLP and engineered-feature Random Forest on one batch and evaluated them on the other, then reversed the training and test batches. Model selection used only the training batch. Across 20 runs in each direction, all four models had negative mean *R*^2^ for both local and whole-nucleus Hoechst intensity, indicating poor generalization of absolute intensity predictions between these two batches. The batches also differ in biological and acquisition conditions, so the result cannot isolate cell-type effects or establish a single cause for the distribution shift. The present intensity-versus-position finding is therefore restricted to the evaluated nucleus-grouped setting; independent-acquisition generalization remains unresolved.

## 4 Discussion and Conclusions

Our findings in the study suggest that the dynamics of chromatin loci encodes information about both the global and local chromatin environment, while carrying limited information about the relative positioning of genomic loci with respect to the nuclear periphery. The ability to predict both global and local Hoechst intensity is consistent with an association between DNA motion and the chromatin environment, but does not establish that chromatin density causes the observed motion differences. At the cellular scale, global chromatin states arising from processes such as cell-cycle progression [18, 19] or apoptosis [20] may shape chromatin mobility throughout the nucleus. At a more local scale, increased chromatin density may directly alter the diffusive properties of neighboring genomic loci by changing the physical constraints and crowding of the surrounding environment. In contrast, although nuclear positioning has been linked to gene regulation and transcriptional activity [21], the relationship between locus-to-membrane distance and chromatin dynamics may be too weak, indirect, or context-dependent to be reliably captured from short DNA trajectories alone.

Our work establishes a scalable computational framework for quantitative analysis of genomic DNA dynamics and provides a foundation for future large-scale representation learning on chromatin trajectory datasets. Several limitations should be noted. First, the current dataset is relatively small and encompasses limited chromatin-state diversity, favoring models with smaller capacity, as suggested by the performance of Random Forest and CNN-medium relative to CNN-large in the original evaluations. Second, the current image analysis pipeline employs stringent filtering criteria that reject a fraction of correctly tracked trajectories and preferentially yields short trajectories, thereby limiting the temporal information available for modeling. Moreover, because global and local Hoechst intensity may be influenced by experimental variation across imaging sessions, additional validation in independently acquired and standardized datasets will be necessary to establish that the observed relationships primarily reflect biological rather than technical differences.

Predicting Hoechst intensity provides a proof-of-principle test against an independently measured nuclear readout. It does not establish information beyond static imaging or a specific oscillatory mechanism. The repeated-split analyses retain intensity-associated signal. Deep learning showed no clear advantage over Random Forest.

Cross-batch evaluation tested whether the intensity-associated signal transferred between independently acquired datasets. Absolute Hoechst intensity differed between imaging batches, so differences in measurement scale can contribute to poor calibration and negative *R*^2^. Correlation is less sensitive to these scale differences, but the observed cross-batch Pearson correlations were also weak (approximately *−*0.12 to 0.28 across the four model families and both absolute-intensity targets). The batches also differ in cell type, genomic locus and experimental design. This comparison therefore tests transfer across simultaneous biological and acquisition shifts. With only two batches, we cannot isolate the contributions of these factors or attribute the loss of generalization solely to intensity-scale differences. Matched imaging of the same loci across multiple batches, with standardized staining and acquisition conditions, will be needed to distinguish calibration effects from changes in the relationship between motion and chromatin environment.

Future work will focus on improving trajectory extraction, expanding the dataset to additional cell types and genomic loci, and leveraging larger-scale datasets to investigate whether chromatin dynamics can reveal additional aspects of nuclear organization and cellular state. Although this study focused on two-dimensional chromatin trajectories, recent advances in live-cell super-resolution microscopy and single-particle tracking are increasingly enabling the measurement of three-dimensional genome dynamics, providing exciting opportunities for future extension of our computational framework to 3D chromatin trajectory datasets.

## A Acknowledgements

X.C. acknowledges support from the Siebel Scholars Foundation. Y.Z. acknowledges support by Stanford School of Medicine Dean’s Postdoctoral Fellowship. The work is supported by the National Institute of Neurological Disorders and Stroke of NIH (DP1NS137219), the National Cancer Institute (R01CA266470), and an NSF CAREER award (2046650). The Oligo-LiveFISH imaging experimental work was supported by the National Human Genome Research Institute (NHGRI) of NIH (R21HG013133). The content is solely the responsibility of the authors and does not represent the official views of the NIH. L.S.Q. is a Chan Zuckerberg Biohub investigator.

## B Data and Code Availability

The datasets used in this study are available from the following sources: The raw imaging datasets will be shared by the lead contact upon request. Examples of raw imaging data are available at https://github.com/QilabGitHub/Oligo-LiveFISH-ML/tree/main/trajectory_extraction/example_data. The extracted DNA trajectories, engineered features from DNA trajectories, and extracted cellular features are available at Stanford Data Repository (https://doi.org/10.25740/hq850dt4977).

The code for extracting DNA trajectories, cellular feature, building baseline and deep learning models are available in the Qilab Github repository. Full modeling result matrices are available as Supplementary Tables at Stanford Data Repository: `traditional_ml_results/grouped_model_comparison.csv` and `deep_learning_7target_results/dl_extended_raw_results.csv`.

## C Author Contributions

X.C., Y.Z., L.S.Q. conceived the project. X.C. led the computational work and developed the pipeline for analyzing DNA trajectories from raw images. Y.Z. advised on imaging data analysis and biological interpretation. K.W. performed nuclear segmentation and deep learning analyses. T.-K.C. implemented the DNA trajectory pipeline and baseline models. N.S. developed the pipeline for cellular feature extraction. Z.Z. optimized the pipeline for analyzing DNA trajectory and performed modeling on additional datasets. L.S.Q. supervised the study, provided resources, and guided the manuscript editing. All original authors contributed to writing and approved the original submitted manuscript.

## References

[1] Y. Zhu, W. E. Moerner, and L. S. Qi. CRISPR-Cas-based live cell imaging of genome dynamics. Nature Reviews Genetics, 2026. doi:10.1038/s41576-026-00949-z.

[2] J. Dekker, A. Belmont, M. Guttman, V. O. Leshyk, J. T. Lis, S. Lomvardas, L. A. Mirny, C. O’Shea, P. J. Park, B. Ren, J. C. R. Politz, J. Shendure, S. Zhong, and the 4D Nucleome Network. The 4D nucleome project. Nature, 549(7671):219–226, 2017. doi:10.1038/nature23884.

[3] Y. Zhu, A. Balaji, M. Han, et al. High-resolution dynamic imaging of chromatin DNA communication using Oligo-LiveFISH. Cell, 188:3310–3328.e27, 2025.

[4] A. Archit, L. Freckmann, S. Nair, et al. Segment Anything for Microscopy. Nature Methods, 22:579–591, 2025. doi:10.1038/s41592-024-02580-4.

[5] Y. Zhu, S. Mohapatra, and J. C. Weisshaar. Rigidification of the Escherichia coli cytoplasm by the human antimicrobial peptide LL-37 revealed by superresolution fluorescence microscopy. Proceedings of the National Academy of Sciences of the United States of America, 116(3):1017–1026, 2019. doi:10.1073/pnas.1814924116.

[6] Y. Zhu, M. Mustafi, and J. C. Weisshaar. Biophysical properties of Escherichia coli cytoplasm in stationary phase by superresolution fluorescence microscopy. mBio, 11(3):e00143–20, 2020. doi:10.1128/mBio.00143-20.

[7] L. von Diezmann, Y. Shechtman, and W. E. Moerner. Three-dimensional localization of single molecules for super-resolution imaging and single-particle tracking. Chemical Reviews, 117(11):7244–7275, 2017. doi:10.1021/acs.chemrev.6b00629.

[8] C. Schirripa Spagnolo and S. Luin. Trajectory Analysis in Single-Particle Tracking: From Mean Squared Displacement to Machine Learning Approaches. International Journal of Molecular Sciences, 25(16):8660, 2024. doi:10.3390/ijms25168660.

[9] M. C. Gonz’alez, C. A. Hidalgo, and A.-L. Barab’asi. Understanding individual human mobility patterns. Nature, 453(7196):779–782, 2008. doi:10.1038/nature06958.

[10] J. Guo, S. Du, Z. Ma, H. Huo, and G. Peng. A model for animal home range estimation based on the active learning method. ISPRS International Journal of Geo-Information, 8(11):490, 2019. doi:10.3390/ijgi8110490.

[11] O. Shukron, M. Hauer, and D. Holcman. Two loci single particle trajectories analysis: Constructing a first passage time statistics of local chromatin exploration. Scientific Reports, 7:10346, 2017. doi:10.1038/s41598-017-10842-9.

[12] P. Geurts, D. Ernst, and L. Wehenkel. Extremely randomized trees. Machine Learning, 63(1):3–42, 2006.

[13] N. Granik, L. E. Weiss, E. Nehme, M. Levin, M. Chein, E. Perlson, Y. Roichman, and Y. Shechtman. Single-particle diffusion characterization by deep learning. Biophysical Journal, 117(2):185–192, 2019. doi:10.1016/j.bpj.2019.06.015.

[14] S. Bo, F. Schmidt, R. Eichhorn, and G. Volpe. Measurement of anomalous diffusion using recurrent neural networks. Physical Review E, 100(1):010102, 2019. doi:10.1103/PhysRevE.100.010102.

[15] G. Muñoz-Gil, G. Volpe, M. A. Garcia-Parajo, et al. Objective comparison of methods to decode anomalous diffusion. Nature Communications, 12:6253, 2021. doi:10.1038/s41467-021-26320-w.

[16] S. Bai, J. Z. Kolter, and V. Koltun. An empirical evaluation of generic convolutional and recurrent networks for sequence modeling. arXiv preprint 1803.01271, 2018.

[17] F. Pedregosa, G. Varoquaux, A. Gramfort, V. Michel, B. Thirion, O. Grisel, M. Blondel, P. Prettenhofer, R. Weiss, V. Dubourg, J. Vanderplas, A. Passos, D. Cournapeau, M. Brucher, M. Perrot, and E. Duchesnay. Scikit-learn: Machine learning in Python. Journal of Machine Learning Research, 12:2825–2830, 2011.

[18] N. Naumova, M. Imakaev, G. Fudenberg, Y. Zhan, B. R. Lajoie, L. A. Mirny, and J. Dekker. Organization of the mitotic chromosome. Science, 342(6161):948–953, 2013. doi:10.1126/science.1236083.

[19] T. Nagano, Y. Lubling, C. Várnai, C. Dudley, W. Leung, Y. Baran, N. Cohen, S. Wingett, P. Fraser, and A. Tanay. Cell-cycle dynamics of chromosomal organization at single-cell resolution. Nature, 547(7661):61–67, 2017. doi:10.1038/nature23001.

[20] M. J. Hendzel, W. K. Nishioka, Y. Raymond, C. D. Allis, D. P. Bazett-Jones, and J. Th’ng. Chromatin condensation is not associated with apoptosis. Journal of Biological Chemistry, 273(38):24470–24478, 1998.

[21] H. Wang, X. Xu, C. M. Nguyen, Y. Liu, Y. Gao, X. Lin, T. Daley, N. H. Kipniss, M. La Russa, and L. S. Qi. CRISPR-mediated programmable 3D genome positioning and nuclear organization. Cell, 175(5):1405–1417.e14, 2018. doi:10.1016/j.cell.2018.09.013.

