## Supplementary Information for "Associations Between Genomic DNA dynamics and Chromatin Density Features in Living Cells"

### Original CrisprTrack workflow

1. Segment nuclei with $\mu$SAM; filter masks by size and border proximity, split low-solidity candidates, merge plausible fragments and remove duplicate masks. Register each nuclear crop and its channels.
2. Extract reference trajectories from the time-averaged reference channel; track candidates frame by frame with mask checks and resolve overlapping candidates.
3. Independently detect, Gaussian-localize and link spots in each channel, allowing the stated displacement and blinking-gap limits.
4. Match reference and localized tracks by mean distance over shared frames. Reject pairs with mean distance above 2,000 nm or fewer than five shared frames.
5. Register accepted positions to nuclear masks, extract image-derived targets and construct trajectory inputs. Keep outer training and test nuclei separate.

### Additional repeated-split results for all prediction targets

Table S1: **Mean $R^2$ across 20 nucleus-grouped runs.** RF-fp denotes the 15-descriptor random forest. Model loaders can admit different records. These are archived descriptive results, with the selection and uncertainty qualifications in Section 2.6.

| Target | CNN | LSTM | RF-eng | RF-fp | MLP-eng |
| --- | ---: | ---: | ---: | ---: | ---: |
| Local Hoechst mean | 0.379 | 0.185 | 0.409 | 0.399 | 0.238 |
| Nuclear Hoechst mean | 0.396 | 0.211 | 0.426 | 0.435 | 0.260 |
| Nuclear area | -0.045 | 0.183 | -0.081 | -0.042 | 0.147 |
| Local/nuclear ratio | 0.075 | 0.148 | 0.278 | 0.314 | 0.174 |
| Boundary distance | 0.020 | 0.012 | 0.116 | 0.031 | 0.105 |
| Centroid distance | 0.000 | 0.006 | 0.099 | 0.030 | 0.044 |
| Radial position | 0.005 | -0.047 | 0.075 | 0.017 | 0.026 |

Table S2: **Mean Pearson correlation across 20 nucleus-grouped runs.** RF-fp denotes the 15-descriptor random forest. Model loaders can admit different records. These are archived descriptive results, with the selection and uncertainty qualifications in Section 2.6.

| Target | CNN | LSTM | RF-eng | RF-fp | MLP-eng |
| --- | ---: | ---: | ---: | ---: | ---: |
| Local Hoechst mean | 0.671 | 0.575 | 0.690 | 0.657 | 0.524 |
| Nuclear Hoechst mean | 0.675 | 0.571 | 0.701 | 0.674 | 0.548 |
| Nuclear area | 0.222 | 0.489 | 0.455 | 0.444 | 0.495 |
| Local/nuclear ratio | 0.314 | 0.416 | 0.534 | 0.562 | 0.428 |
| Boundary distance | 0.227 | 0.239 | 0.392 | 0.311 | 0.334 |
| Centroid distance | 0.182 | 0.243 | 0.331 | 0.262 | 0.237 |
| Radial position | 0.175 | 0.115 | 0.300 | 0.221 | 0.198 |
